# PRAME-Targeting TCR mimic CAR T cells Demonstrate Anti-Leukemia Efficacy in Preclinical Patient-Derived Models of Acute Myeloid Leukemia

**DOI:** 10.64898/2026.12.17.774909

**Authors:** Danielle C. Kirkey, Melia Blankenfeld, Tiffany Hylkema, Grace Hawkins, Isabel Lira, Cyd Nourigat McKay, Logan Wallace, Jack Peplinski, Rhonda Ries, Anisha Loeb, Laura Pardo, Michael R Loken, Keith R Loeb, Quy Le, Concetta Quintarelli, David Scheinberg, Cheng Liu, Franco Locatelli, Soheil Meshinchi

## Abstract

*PRAME, Preferentially Expressed Antigen in Melanoma*, is a cancer-testes antigen aberrantly expressed in acute myeloid leukemia (AML) without expression in normal hematopoietic cells, making it an ideal immunotherapeutic target. *PRAME* is an intracellular antigen traditionally inaccessible to targeting by CAR T cells; however, utilizing a novel PRAME-targeting TCR mimic CAR T cell which incorporates a TCR mimic antibody that recognizes the PRAME/HLA-A2*01 peptide:MHC complex on the cell surface, PRAME can be effectively targeted on the cell surface. To evaluate efficacy in clinically relevant patient-derived xenograft (PDX) models of high-risk AML, we established *in vivo* models derived from patients with *KMT2A*-rearranged AML and *CBFA2T3::GLIS2* AML, both highly refractory subtypes of AML. Treatment with PRAME TCR mimic CAR T cells led to eradication of leukemia in these highly aggressive PDX models. This study demonstrates preclinical efficacy of PRAME TCR mimic CAR T cells without risk of target-dependent hematopoietic toxicity providing support for translation to clinical trial.

**Statement of significance:** PRAME TCR mimic CAR T cells display potent anti-leukemia activity against high-risk patient-derived xenograft models of acute myeloid leukemia with efficacy in both high and low antigen density models. Normal hematopoietic stem and progenitor cells do not express PRAME limiting the risk for hematopoietic toxicity. PRAME TCR mimic CAR T cells provide a leukemia-restricted target ready for translation to clinical trial.

## Introduction

Despite advances in B-cell malignancies^1,2^, shared antigen expression in acute myeloid leukemia (AML) and normal hematopoiesis has limited effective utilization of immunotherapies for AML.^3^ CAR Ts targeting CD33 or CD123 are being evaluated for AML with little efficacy to date, highlighting the need for novel targets.^3-7^ We previously identified PRAME (*Preferentially Expressed Antigen in Melanoma*) to be highly expressed across multiple subtypes of AML with no expression in normal hematopoiesis making it an ideal immunotherapeutic target.^8^

PRAME is a cancer-testis antigen expressed in numerous malignancies that acts as a transcriptional repressor of the retinoic acid receptor.^9-13^ Since PRAME is an intracellular protein, we developed a TCR mimic antibody, Pr20, targeting the PRAME (ALY) peptide/HLA-A2*01 complex.^14^ PRAME is aberrantly expressed in high-risk AML subtypes, including *KMT2A*-rearranged (*KMT2A*-r) and *CBFA2T3::GLIS2* AML, both highly refractory subtypes of AML associated with dismal outcomes.^15,16^ There is tremendous need to develop novel therapeutics for these highly aggressive AML subtypes.

Given the intrinsic biologic differences seen across subtypes of AML and inherent heterogeneity, it is imperative to assess preclinical evaluations utilizing clinically relevant patient-derived models of AML. Therefore, to expand upon our prior preclinical work targeting PRAME with novel TCR mimic CAR T cells, we developed patient-derived xenograft (PDX) models of two highly aggressive subtypes of AML including a *KMT2A*-r AML PDX and an aggressive *CBFA2T3::GLIS2* AML PDX model with inherently unique biologic characteristics and demonstrate potent anti-leukemia efficacy following treatment with PRAME CAR T cells. Additionally, to evaluate risk of hematopoietic toxicity, we validated lack of PRAME expression in normal human cord blood stem cells with lack of toxicity following treatment with PRAME-targeting CAR T cells in a humanized engineered mouse model engrafted with normal cord blood stem cells. This work supports the therapeutic potential of targeting PRAME using TCR mimic CAR T cells with robust preclinical anti-leukemic efficacy in diverse clinically relevant model systems of AML.

## Results

### PRAME is enriched in high-risk subtypes of pediatric AML

Our previous transcriptomic analysis identified PRAME expression in one-third of AML patients^8^ with significant enrichment seen in patients with *RUNX1::RUNX1T1* (87%), *NUP98-KDM5A* (81%), KMT2A-rearranged AML (37%), and nearly universal expression in *CBFA2T3::GLIS2* AML. Within the *KMT2A*-r cohort, PRAME is predominantly expressed in high-risk fusions including *KMT2A::ELL* (mean TPM 5.2), *KMT2A::MLLT1* (mean TPM 14.68) *KMT2A::MLLT4* (mean TPM 17.17) and *KMT2A::MLLT10* (mean TPM 8.6). Notably there is also universal expression of PRAME in patients with myeloid disorders of Down Syndrome (ML-DS). While there is variable transcript and/or protein expression between patients, PRAME+ patients have homogenous expression on their leukemic blasts supporting its promise as a therapeutic target (**Figure 1A,B,D**). Importantly there is no expression of PRAME in human CD34+ hematopoietic stem and progenitor cells (HSPCs) (**Figure 1C,D**) and no transcript expression in normal bone marrow or CD34+ peripheral blood.^8^

**Figure 1.**
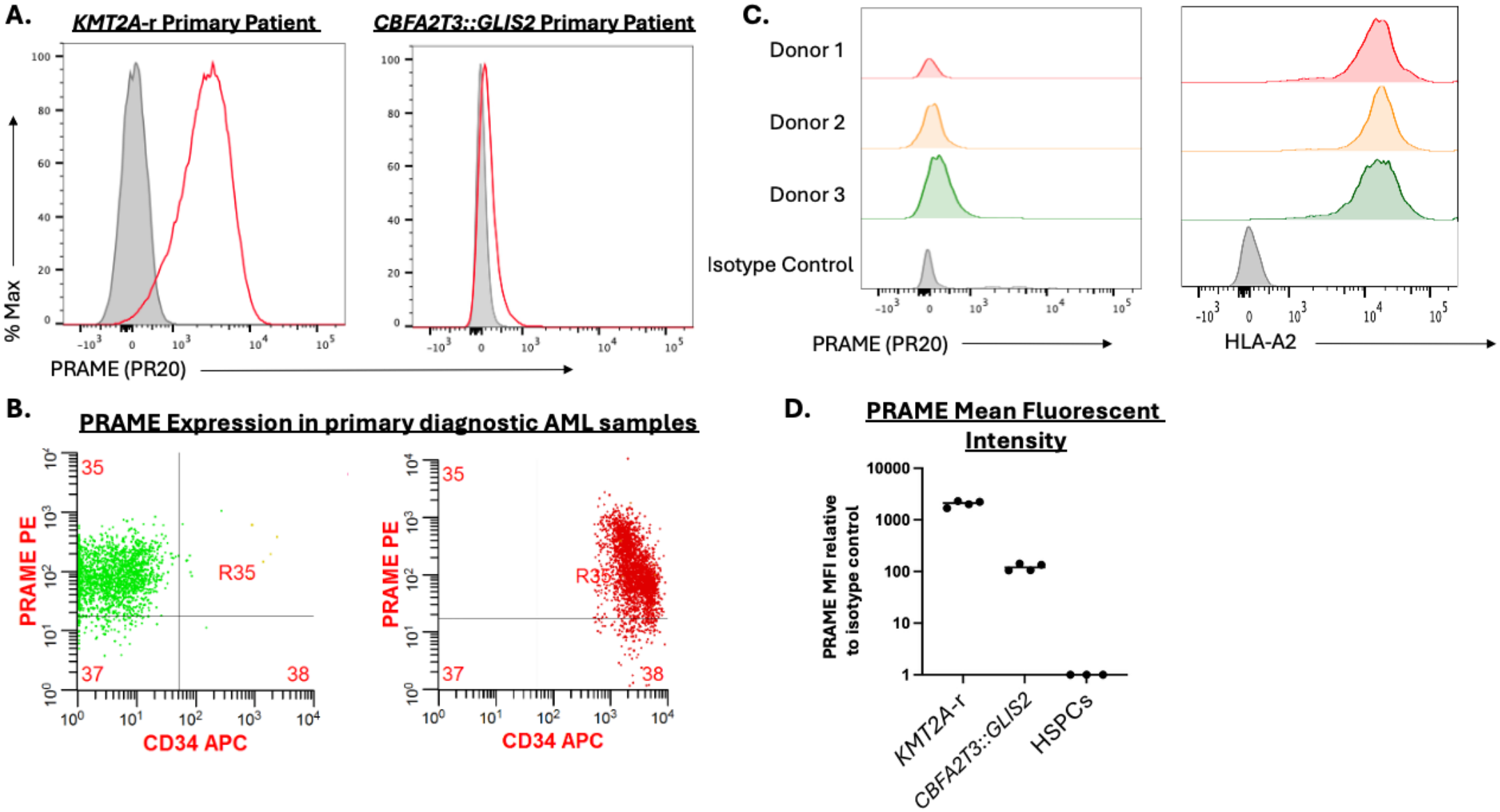
PRAME:HLA-A2 cell surface expression in AML but not in normal hematopoietic cells. **A.** Flow histogram plots of PRAME expression in in the primary patient samples used to generate the *KMT2A*-r and *CBFA2T3::GLIS2* AML PDX models, respectively **B**. Flow cytometry dot plots of representative diagnostic AML patient samples showing homogenous PRAME expression via the Pr20 antibody (y-axis) and CD34 expression (x-axis) **C**. Flow cytometry histogram plots of PRAME expression (left) and HLA-A2 (right) in human hematopoietic stem/progenitor cells (HSPCs) sample from 3 different donors **D**. Graphical representation of mean fluorescent intensity (MFI) of PRAME cell surface expression relative to isotype control of *KMT2A*-r and *CBFA2T3::GLIS2* PDX leukemia-bearing mice (N=4 each) and HLA-A2+ hematopoietic stem/progenitor cells (N=3).

To extend our prior preclinical evaluations to clinically relevant models, we generated AML patient-derived xenograft (PDX) models from two PRAME+ high-risk AML cases. We selected a *KMT2A*-r model with high PRAME expression (**Figure 1A**) and an aggressive *CBFA2T3::GLIS2* AML PDX with significantly lower PRAME expression compared to *KMT2A*-r leukemias (max TPM 23 vs. 228, respectively) (**Figure 1A**).

### PRAME CAR T cells eradicate leukemia in KMT2A-rearranged AML PDX model

*KMT2A*-r PDX cell engraftment was confirmed by imaging in all groups followed by treatment with PRAME CAR T or unmodified T-cells **(Figure 2A)**. All unmodified T-cell treated mice showed disease progression by Day 41 with eradication of disease in PRAME CAR T treated mice **(Figure 2B)**. Leukemia was detected in the PB of all unmodified T-treated mice by Day 62, with no detectable leukemia in CAR T treated mice (**Figure 2C)**. Rapid CAR T expansion occurred by Day 6 followed by expected contraction to an undetectable level at Day 28 **(Figure 2D)**. Tissue analysis at necropsy confirmed the presence of PRAME^+^/HLA-A2^+^ AML in all unmodified T-cell treated mice with no leukemia detected in any tissues of CAR T cell treated mice (**Figure 2E)** resulting in 100% disease-free survival (p= 0.001) **(Figure 2F)**. PRAME CAR T treatment significant improved overall survival compared to unmodified T cells (p=0.0047) (**Figure 2G)**.

**Figure 2.**
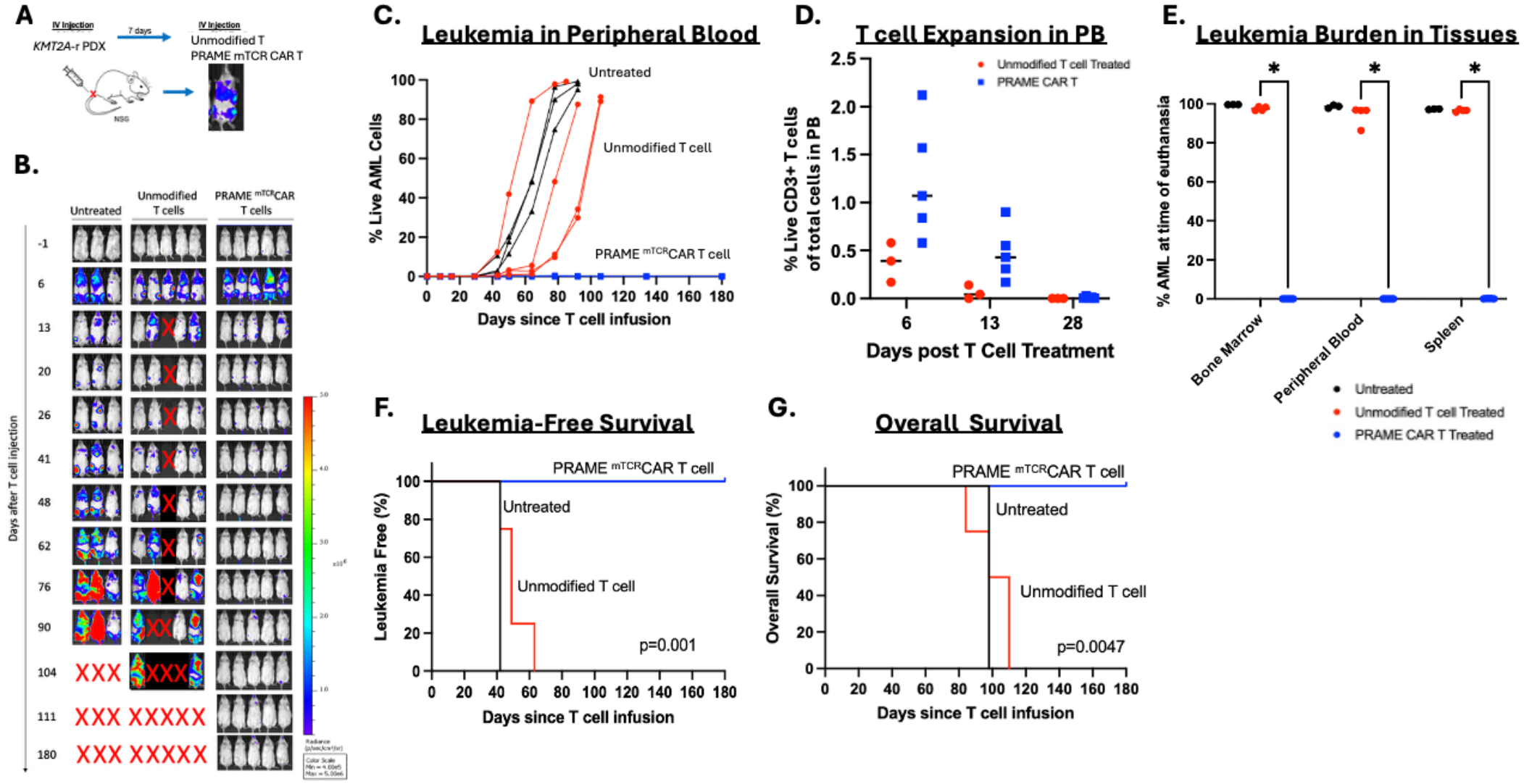
PRAME TCR mimic CAR T cells eradicate leukemia and prolong survival in *KTM2A*-r PDX AML preclinical model. **A.** *In vivo* experimental design for KMT2Ar PDX model **B**. Bioluminescent imaging of KMT2Ar PDX leukemia-bearing mice untreated or treated with unmodified or PRAME CAR T cells. N=5 mice per group for each T-cell treated group and N=3 for untreated group. Shown are images at the indicated timepoints **C**. Leukemia burden in the peripheral blood measured by flow cytometry at specified time points. **D**. Levels of human CD3+ T cells detected in the peripheral blood by flow cytometry. PRAME CAR T treated mice (blue) and unmodified T-cell control mice (red). **E**. Percentage of live AML cells detected by flow cytometry in the bone marrow, peripheral blood and spleen at the time of necropsy in untreated (black), unmodified T-cell treated (red) and PRAME CAR T cell treated (blue) mice **F**. Kaplan-Meier leukemia-free survival curve. Statistical differences in survival using Log-rank Mantel-Cox **G**. Kaplan-Meier overall survival curve. Statistical differences in survival using Log-rank Mantel-Cox.

### PRAME CAR T cells eradicate leukemia in *CBFA2T3::GLIS2* AML PDX model

In a highly aggressive *CBFA2T3::GLIS2* AML PDX model, uniform AML engraftment with initial rapid expansion of leukemia was seen in all mice. Disease continued to expand exponentially in control mice, while leukemia became undetectable in CAR T treated mice by Day 14 post-treatment **(Figure 3A, B)**. There was significant expansion of circulating CAR T cells at Day 14 driven by the high disease burden with minimal T cells detected in control mice **(Figure 3C)**. There was evidence of PRAME CAR T persistence with expansion following development of low-level disease in one CAR T treated mice at Day 71 (asterisk Figure 2B) leading to subsequent leukemia eradication. Unmodified T-cell treated mice required euthanasia within 16 days post-treatment whereas 4 of 5 PRAME CAR T treated mice survived the 180-day duration of the experiment (p=0.0027) **(Figure 3D)**. One CAR T treated mouse required euthanasia at Day 48, with PRAME-negative leukemia detected suggesting antigen escape leading to disease progression (**Figure 3E)**. In all control mice, PRAME+ leukemia infiltrated all tissues while no leukemia was detected in the remaining 4 PRAME CAR T treated mice.

**Figure 3.**
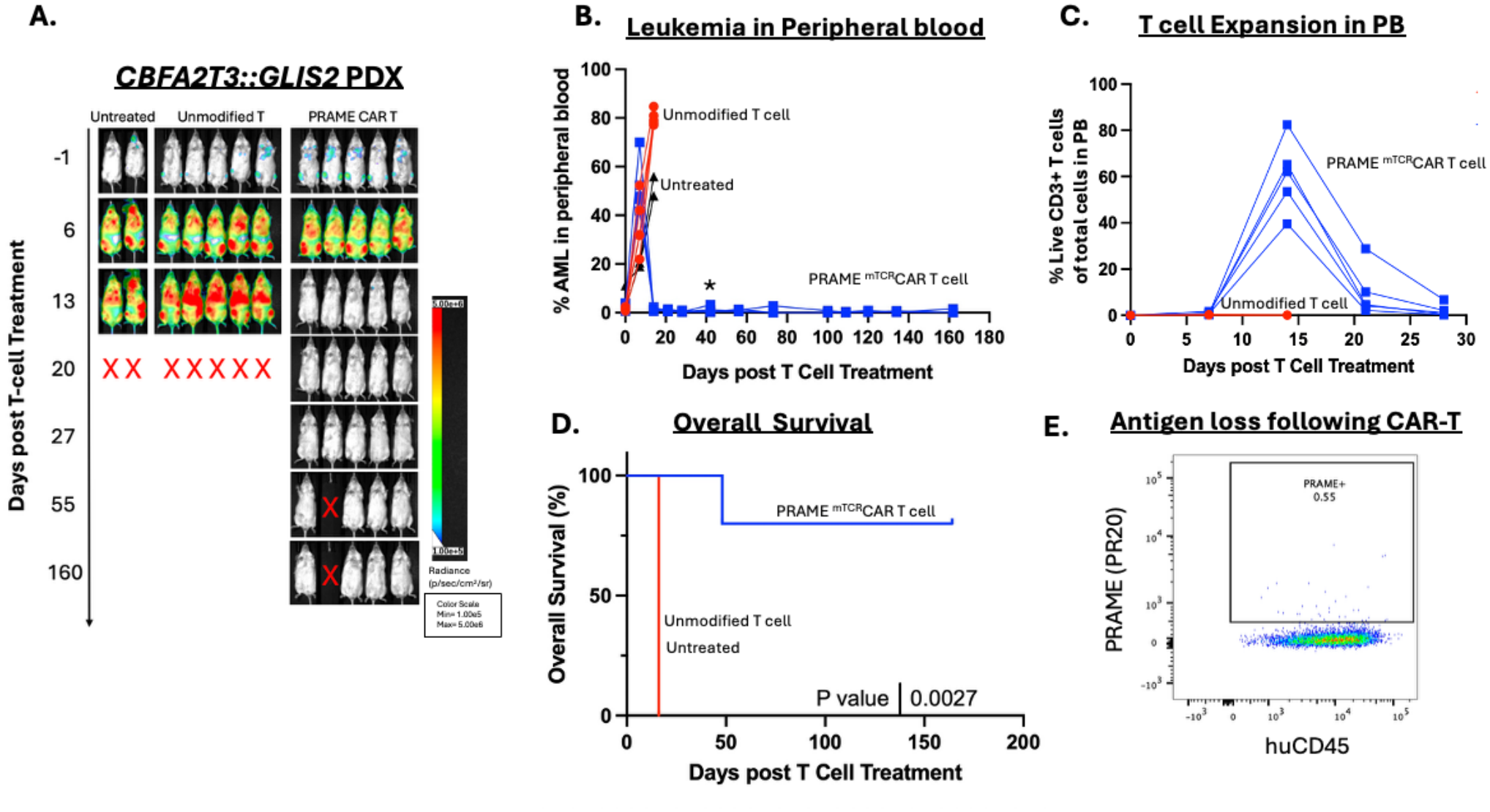
PRAME TCR mimic CAR T cells eliminate leukemia and improve survival in *CBFA2T3::GLIS2* AML *in vivo* model. **A.** Bioluminescent imaging of *CBFA2T3::GLIS2* AML PDX leukemia-bearing mice untreated or treated with unmodified T or PRAME CAR T-cells. N=5 mice per group for each T cell treated group and N=2 for untreated group. Shown are images at the indicated timepoints. **B**. Leukemia burden in the peripheral blood measured by flow cytometry at specified time points. **C**. Expansion of human CD3+ T cells detected in the peripheral blood by flow cytometry in unmodified T-cell treated (red) and PRAME CAR T cell treated (blue) mice **D**. Kaplan-Meier overall survival curve. Statistical differences in survival using Log-rank Mantel-Cox. **E**. Flow cytometry plot of PRAME CAR T treated mouse with antigen loss. Pr20 (PRAME) on y-axis, huCD45 on x-axis.

## Discussion

Outcomes for patients with AML remain dismal with effective therapies urgently needed.^16,17^ Significant effort is underway to develop safe and efficacious CAR T cells directed against AML, requiring identification of tumor-specific targets to limit hematopoietic toxicity. PRAME is an ideal immunotherapeutic target in AML with no expression in normal hematopoiesis or normal tissues (except testes), limiting potential risk for on-target/off-tumor toxicities. We previously demonstrated specificity of the Pr20 antibody and PRAME CAR T cells which require both PRAME and HLA-A2*01 to allow antibody binding and CAR T efficacy.^8,14^ Here, we extend to refractory PRAME^+^/HLA-A2^+^ AML PDX models demonstrating remarkable efficacy, even in the low-antigen *CBFA2T3::GLIS2* PDX model supporting inclusion of all PRAME+ patients, even with low expression, in clinical trials.

Given the broad expression of PRAME in cancer, there is a substantial body of safety data from clinical trials targeting PRAME with TCR-T cells, NK cell engagers or T-cell engagers supporting the safety and therapeutic rationale for developing novel PRAME-targeting approaches.^18-22^ Recent reports have demonstrated clinical efficacy of targeting PRAME in solid tumors including Brenetafusp, a PRAME-targeting TCR bispecific^23^, and autologous PRAME TCR-T cell therapy^24-25^. Collectively these clinical responses support expansion of PRAME-targeting therapies to hematologic malignancies. Of note, these therapies target other PRAME peptides, rather than the ALY epitope that our CAR T recognizes, therefore, careful safety evaluation in Phase 1 studies will be essential.

Prior studies have suggested low cell surface antigen density may preclude high efficacy of T-cell directed therapies. While further studies are needed to determine the exact mechanism allowing our PRAME CAR T cells to retain efficacy at low antigen densities, the data presented supports that PRAME CAR T cells are highly effective even with low antigen density of the *CBFA2T3::GLIS2* AML PDX model.

In addition to translating this therapeutic modality into clinical trial, this work provides rationale for further development of TCR mimic CAR T cells against other intracellular tumor-restricted antigens, as well as expansion of PRAME CAR T cells to other hematologic and non-hematologic malignancies.

## Methods

### Primary Specimen

Frozen mononuclear CD45+ cells isolated from AML diagnostic bone marrow samples were obtained from the Children’s Oncology Group.^8^ PRAME expression was assessed by flow cytometry and used to develop PDX models. Human umbilical cord blood was obtained from normal deliveries at Swedish Medical Center in Seattle, Washington, USA. All specimens used in this study were obtained after written consent was obtained. Research was performed with approval by FHCC Institutional Review Board (protocol #5608). The study was conducted in accordance with the Declaration of Helsinki.

### PRAME ^mTCR^CAR T Cell Generation

Generation of the PRAME ^mTCR^CAR construct and CAR T cells is described previously.^8^ Purified CD4+ and CD8+ T cells were cultured in CTL medium (RPMI supplemented with 10% human serum, 2% L-glutamine,1% penicillin-streptomycin, 0.5 mol/L β-mercaptoethanol, and 50 U/mL interleukin 2 at 37°C in 5% CO2.

### Patient Derived Xenograft Generation & *in vivo* Experiments

Primary AML bone marrow specimens were thawed and engrafted into irradiated NSG-SGM3 mice via tail vein injection at 2x10^6^ cells/mouse. Leukemia cells were collected from mice, cultured on Retronectin-coated plates and transduced with GFP/luciferase lentivirus via spinoculation at 800g x 90 minutes at 25°C in HOPE medium supplemented with 8 μg/mL protamine sulfate. Transduced cells were washed with PBS and serially transplanted until tertiary xenografts were generated. For *in vivo* experiments, luciferase+ tertiary PDX cells were injected into irradiated NSG-SGM3 mice via tail vein at 1×10^6^ cells/mouse. 7-days later, mice were treated with 5×10^6^ PRAME CAR or unmodified T-cells via tail vein injection. Leukemia was measured weekly by bioluminescence imaging. Leukemia and T-cell expansion were monitored by peripheral blood (PB) flow cytometry starting 1-week post-T-cell injection. Mice were euthanized when they exhibited symptomatic leukemia. Tissues were harvested at necropsy and analyzed for the presence of human cells. Studies were approved by FHCC institutional animal care and use committee (protocol #51068).

### Flow Cytometric Analysis of Xenograft Cells

To confirm PRAME expression on target cell lines and primary samples from patients with AML, cells were washed in 2% fetal bovine serum (FBS) in PBS, blocked with in a solution of 2% Human AB Serum (HABS, Gemini Bio, catalog no. 100-512) in PBS, then stained with PE-conjugated antihuman Pr20 antibody and APC–conjugated HLA-A2 antibody for 20 minutes on ice. Labeled cells were washed with PBS and resuspended in 2% FBS/PBS before flow cytometric analysis. Tissues were harvested from PDX mice at necropsy and passed through a 70 μm cell strainer to dissociate tissues into single cells before antibody staining. Cells from mouse PB were processed with red blood cell lysis buffer. Processed cells were washed in 2% FBS in PBS, blocked in 2% HABS in PBS, then stained with a cocktail including 4′,6-diamidino-2 phenylindole (DAPI) and fluorescently labeled monoclonal antibodies APC-conjugated anti-mouse CD45.1 (BD Pharmigen, catalog no. 558701), BUV805-conjugated antihuman CD45 (BD Biosciences, catalog no. 612891), APC-eFlour780-conjugated antihuman CD19 (Invitrogen, catalog no. 47-0198-42), PE cyanine 7–conjugated antihuman CD3 (BD Horizon, catalog no. 564001), BV605-conjugated antihuman CD4 (BioLegend, catalog no. 317438), BV711-conjugated antihuman CD8 (BD Biosciences, catalog no. 563677), peridinin chlorophyll protein complex/cyanine 5.5–conjugated antihuman CD33 (BioLegend, catalog no. 303414), and PE-conjugated antihuman Pr20 for 20 minutes on ice. Labeled cells were washed with PBS and resuspended in 2% FBS/PBS before flow cytometric analysis. Quantification of cell surface density of the PRAME/HLA-A2 complex was determined via flow cytometry by the clinical laboratory, Hematologics Inc. BD FACSymphony 2 with FACSDiva software (BD Biosciences) was used to assess cell surface expression, and FlowJo software was used for the analysis.

### Statistical Analysis

Log-rank (Mantel-Cox) was used to compare the Kaplan-Meier survival curves between experimental groups. P-values <0.05 were statistically significant.

## Data Sharing Statement

For original data, please contact

## Acknowledgements

We would like to acknowledge all the patients and their families who consented to share their samples for research, without whom this work would not have been possible.

## Authorship Contributions

DCK and TH designed the experiments. DK, MB, TH, LR, GH, IL, CNM, CR, AL, LP, JP, LW, RR performed the experiments and/or analyzed the data. KRL, MRL, and QL provided general scientific guidance. DAS, CQ, FL and SM contributed to experimental analysis and design. DCK, TH, and MB wrote the manuscript. All authors reviewed and edited the manuscript prior to submission.

## Funding

This work was funded by a Conquer Cancer - The Strike 3 Foundation Young Investigator Award, supported by The Strike 3 Foundation (DCK) and the Leukemia Lymphoma Society (LLS) SCOR grant (DCK, SM). Any opinions, findings, and conclusions expressed in this material are those of the authors and do not necessarily reflect those of the American Society of Clinical Oncology® or Conquer Cancer®, or The Strike 3Foundation. This work was supported by NIH P30008748 (DAS), P01 23766 (DAS), R35 CA241894 (DAS), Experimental Therapeutics Center at MSKCC (DAS), and the Cycle for Survival (DAS).

## Conflicts of Interest

LP and MRL are employees of Hematologics, Inc. MRL has equity ownership in Hematoogics, Inc. D.A.S. has equity in, or is a consultant for, or on a Board of: Pfizer, Lilly, Actinium Pharmaceuticals, Arvinas, Eureka Therapeutics, Iovance, Repertoire, and Epics. MSKCC has filed for patent protection behalf of D.A.S. for compositions described in this manuscript.

